# From the Adriatic to the Atlantic: population genomics supports an Adriatic origin for non-native *Bolinus brandaris* in Galicia

**DOI:** 10.64898/2026.12.15.774395

**Authors:** Laura Benestan, Marc Baeta, Youssef Lahbib, Montserrat Ramón, Ciro Rico

## Abstract

Reconstructing marine introductions from distribution records alone is difficult because natural dispersal and human transport can generate similar patterns. The purple dye murex *Bolinus brandaris* is native to the Mediterranean Sea and adjacent northeastern Atlantic waters, but an established population occurs in Galicia, northwestern Spain. Shellfish transfers from the Adriatic Sea have been proposed as the origin of this population, whereas natural expansion along Atlantic Iberia remains an alternative. We analysed genome-wide DArTseq SNPs from Galicia and four reference localities: Huelva, Delta de l’Ebre, Tunisia and Po Delta in the Adriatic Sea. After quality filtering, 9,808 SNPs genotyped in 147 individuals were retained, of which 8,717 putatively neutral loci were used for source inference. K-means clustering on neutral loci (K = 3) and non-negative matrix factorisation (sNMF; K = 4) analyses consistently grouped all Galician individuals with Adriatic specimens, whereas Huelva formed a distinct Atlantic cluster. This pattern supports an Adriatic origin among the sampled alternatives and is inconsistent with gradual northward expansion from southern Atlantic Iberia. Human-mediated transport associated with shellfish movements is therefore the most plausible pathway, although denser Adriatic and Atlantic sampling is required to identify the donor locality and distinguish a single introduction from repeated events.

## 1. Introduction

Human-mediated transport through shipping, aquaculture and shellfish trade can move marine organisms far beyond their natural biogeographic ranges [1, 2]. Because natural dispersal and anthropogenic transport may produce superficially similar distributions, occurrence records and transport histories rarely identify invasion sources on their own. Population genomic data can discriminate among candidate source regions, test alternative colonisation scenarios and reveal pathways that remain cryptic in historical evidence [3–6].

The purple dye murex *Bolinus brandaris* (Linnaeus, 1758) is a commercially valuable predatory muricid gastropod native to the Mediterranean Sea and adjacent northeastern Atlantic waters [7, 8]. In 2007, live individuals and shell accumulations were recorded in the O Grove inlet of the Ría de Arousa, Galicia, well north of the species’ accepted Atlantic range and consistent with a locally established population [9]. Historical records indicate that *B. brandaris* had already been observed in the Ría de Arousa (O Grove) in 1985, although those early records were sporadic and did not provide clear evidence of establishment [10]. The population co-occurred with the non-native banded murex *Hexaplex trunculus*, reinforcing concern that shellfish culture may have acted as a gateway for Mediterranean molluscs [9].

An Adriatic origin was proposed because both muricids had previously been found in material associated with Italian oyster transfers [9]. Under this hypothesis, egg capsules attached to shellfish or other hard material, and/or recently settled juveniles, could have been unintentionally transported with commercial shellfish. This mechanism is biologically plausible for *B. brandaris* because experimental observations indicate that eggs are deposited in protective capsules containing nurse eggs, that hatching occurs after approximately two months, and that post-hatching larvae are lecithotrophic, with settlement at around 1.5 mm shell length [11]. Similar evidence from the co-occurring banded murex *H. trunculus* indicates encapsulated, largely non-planktonic development, with hatchlings completing metamorphosis shortly after hatching [12]. A competing explanation is natural northward range expansion along the Atlantic Iberian coast. These alternatives predict different genomic affinities: stepwise Atlantic expansion should place Galicia closest to Atlantic Iberian populations, whereas long-distance introduction should associate the Galician population with a Mediterranean donor region.

Here, we use genome-wide SNP data to test whether the non-native Galician population is more closely related to Huelva, the nearest sampled Atlantic reference population, or to western, central and Adriatic Mediterranean reference populations. We predict that an Adriatic introduction would be supported if Galicia grouped consistently with the Adriatic sample across neutral clustering analyses while remaining differentiated from Huelva.

## 2. Material and methods

### 2.1. Sampling design

Genotype data were obtained from purple dye murex individuals collected at five localities: Galicia (GA) and Huelva (HU) on the Atlantic coast of Spain, and three Mediterranean localities - Tunisia (TU), the Delta de l’Ebre (DE) and the Po Delta in the Adriatic Sea (AS) (Fig 1).

**Fig 1.**
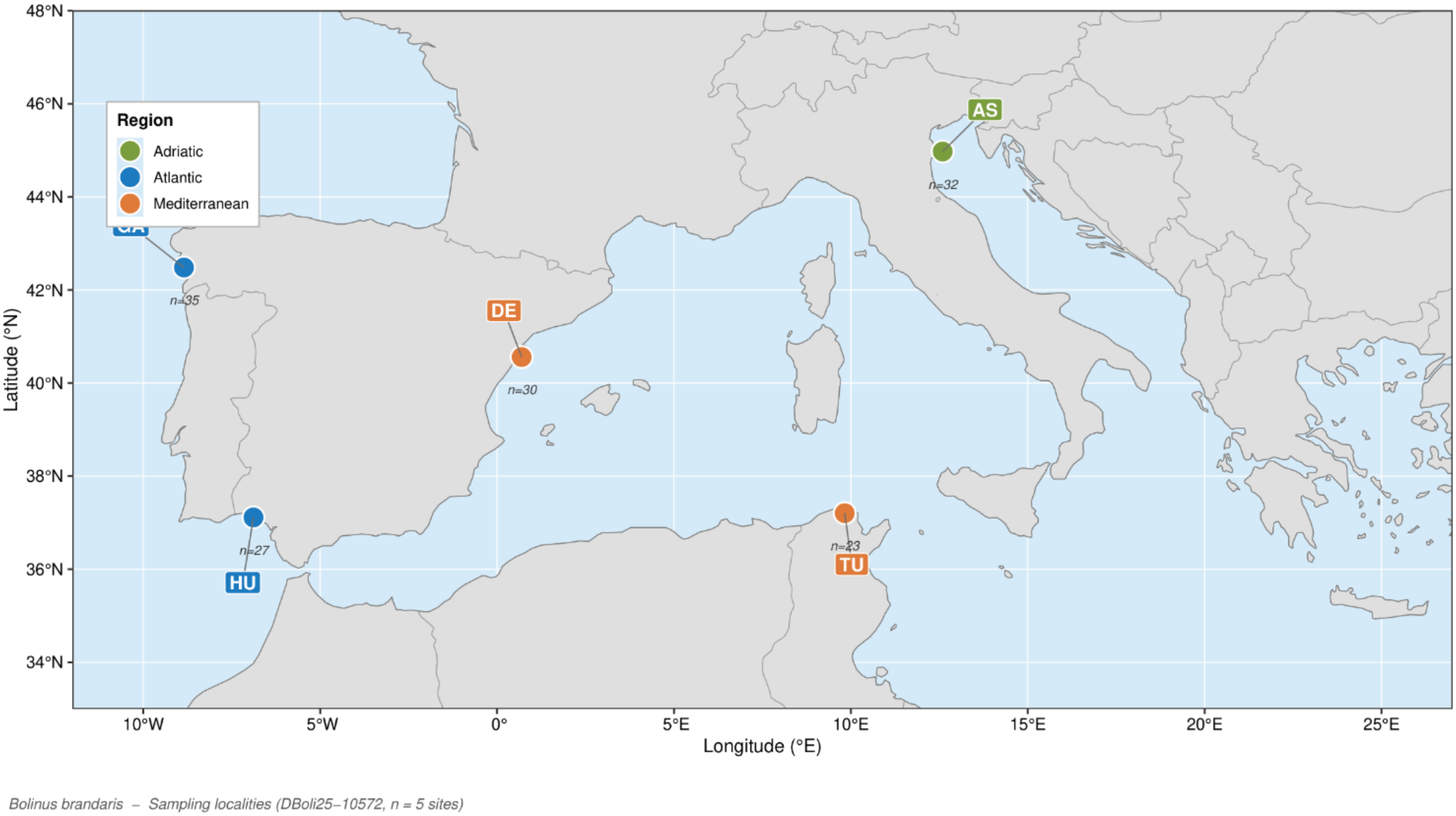
Geographic distribution of the five *Bolinus brandaris* sampling localities included in the population genomic analyses: Galicia (GA), Huelva (HU), Delta de l’Ebre (DE), Tunisia (TU) and the Adriatic Sea (AS). Colours distinguish the geographic grouping used for visualisation, with the Adriatic Sea shown separately because it represents the candidate source region tested in this study. Labels next to each point indicate the number of individuals retained after filtering. Samples were collected between 2022 and 2025 (Table 1). This design contrasts the non-native Galician population with the nearest sampled Atlantic reference population and with western Mediterranean, central Mediterranean and Adriatic reference populations.

**Table 1.** Sampling localities, coordinates, collection years and sample sizes before and after quality filtering.

| **Code** | **Locality** | **Country** | **Sector** | **Coordinates** | **Year** | **N raw** | **N retained** |
|---|---|---|---|---|---|---|---|
| AS | Po Delta | Italy | Adriatic | 44.819167 N<br>12.475278 E | 2022 | 32 | 32 |
| DE | Delta de l’Ebre | Spain | Western Mediterranean | 40.558092 N<br>0.694911 E | 2022 | 30 | 30 |
| GA | Galicia | Spain | North-eastern Atlantic | 42.482522 N<br>8.85135 W | 2025 | 55 | 35 |
| HU | Huelva | Spain | North-eastern Atlantic | 37.182222 N<br>7.261111 W | 2022 | 29 | 27 |
| TU | Northern Tunisia | Tunisia | Central Mediterranean | 37.205556 N<br>9.825278 E | 2025 | 30 | 23 |

### 2.2. DArTseq genotyping and SNP filtering

Genomic DNA was extracted using a magnetic bead-based solid-phase purification protocol [13] and genotyped using the DArTseq™ platform [14]. To ensure high-quality SNP data, we applied a series of filtering steps based on quality metrics provided by the DArTseq™ pipeline, implemented in R using the *dartR* [15], *poppr* [16] and *related* [17] packages. Samples were generated in two DArTseq sequencing batches. The first batch included the 2022 samples from Huelva, Delta de l’Ebre and the Adriatic Sea, whereas the second batch included temporal replicates from these localities together with the Galician and Tunisian samples. Although sequencing was performed in two runs, SNP discovery and genotype calling were conducted jointly by DArT across the combined dataset, thereby reducing the risk of batch-specific SNP ascertainment. For the present invasion-source analysis, the resulting genotype matrix was restricted to the five focal localities: Galicia, Huelva, Delta de l’Ebre, Tunisia and the Adriatic Sea. Because sequencing batch, sampling year and locality are not fully orthogonal, potential batch effects were considered when interpreting the results. Neutral genetic structure was inspected for clustering according to DArTseq sequencing run, and potential plate effects were evaluated using PERMANOVA on Euclidean genetic distances with *vegan::adonis2* using 999 permutations. Pairwise Weir and Cockerham *F_ST_* values were also compared among same-plate and different-plate population pairs. Details of the PERMANOVA models, plate layout and pairwise *F_ST_* comparisons used for the sequencing-batch control are provided in S3 Table.

The analysis began with 30,818 raw SNPs for 176 individuals from the DBoli25-10572 appendix report, which already contained only the five focal localities analysed here. The complete filtering and analysis pipelines were run from the raw DArTseq genotypes. Filters were applied sequentially. Loci were retained when minor allele frequency was > 0.05 and missing genotypes were < 35%; individuals with > 35% missing data were then excluded. Loci showing significant Hardy–Weinberg disequilibrium in at least four of the five localities were removed. Linkage-disequilibrium pruning was not performed in the final analysis. Pairwise relatedness was estimated with the Ritland estimator in related [17]. The final quality-controlled dataset contained 9,808 SNPs in 147 individuals (Table 1). S1 Table summarises the number of loci and individuals retained at each filtering step and details the criteria applied during SNP filtering.

### 2.3. Candidate outlier detection

Candidate outlier loci were identified using two complementary approaches. First, pcadapt [18] was run with K = 3 latent factors (selected from the scree-plot elbow), and loci meeting a Storey false-discovery-rate threshold of q < 0.05 were considered as candidates. Second, OutFLANK [19] was applied as an *F_ST_*-based method using the same q-value threshold. pcadapt identified 1,091 candidate outliers, whereas OutFLANK detected no significant loci. The 1,091 pcadapt loci were therefore retained as a candidate outlier dataset, and the remaining 8,717 SNPs were treated as putatively neutral. Because no individual locus was corroborated by both methods, candidate outliers are interpreted cautiously as putatively adaptive markers rather than as confirmed targets of selection, and source-inference analyses were based primarily on the neutral SNP dataset.

### 2.4. Population structure and diagnostic classification

Population structure was analysed separately for the putatively neutral and candidate outlier datasets. Non-model-based K-means clustering was implemented with find.clusters in adegenet [20], evaluating K = 1–15 with 100 retained principal components, 10 random starts and 10⁵ iterations; the preferred K minimised the Bayesian Information Criterion. For the candidate-outlier dataset, K-means cluster membership probabilities were displayed using discriminant analysis of principal components (DAPC). Ancestry coefficients were estimated by sparse non-negative matrix factorisation (sNMF) in LEA [21] for K = 1–10 with 10 independent runs per K; the preferred solution minimised cross-entropy.

The four neutral sNMF clusters were subsequently used as class labels in a diagnostic analysis with assignPOP [22]. Support-vector-machine classifiers were evaluated by 30 Monte Carlo cross-validation iterations using *F_ST_*-ranked neutral predictors and training proportions of 50%, 70% and 90%; results below focus on 70% training. Because these class labels were inferred from the same genomic dataset, this analysis measures the recoverability of the detected clusters rather than providing an independent test of the Adriatic-source hypothesis. Analyses were conducted in R 4.4.1; package versions and complete scripts will accompany the archived dataset.

## 3. Results

### 3.1. SNP filtering

Of the 30,818 raw SNPs scored in 176 focal individuals, 14,813 remained after the minor-allele-frequency filter and 10,321 after locus-level missing-data filtering. Individual-level missing-data filtering retained 147 individuals. Removal of loci showing recurrent Hardy–Weinberg disequilibrium left 9,808 SNPs, and relatedness filtering did not remove any additional individuals. The final dataset therefore comprised 9,808 SNPs genotyped in 147 individuals (AS = 32, DE = 30, GA = 35, HU = 27 and TU = 23). pcadapt classified 1,091 loci as candidate outliers at q < 0.05, whereas OutFLANK detected none; 8,717 loci were retained as putatively neutral. S1 Table summarises the number of loci and individuals retained at each filtering step and details the criteria applied during SNP filtering.

### 3.2. Neutral population structure

The pcadapt score plot provided an informative visual summary of population differentiation among the five sampling localities (Fig 2). The first two axes separated the samples into three main genomic groups: an Atlantic cluster (Huelva), a Mediterranean cluster (DE and TU), and a combined Galician-Adriatic cluster (GA and AS), reflecting tight clustering and substantial overlap between the two samples. This indicates close genomic affinity between the introduced Galician population and the candidate Adriatic source region. In contrast, the Huelva sample formed a distinct and well-separated Atlantic cluster, clearly differentiated from Galicia, despite both being Atlantic Iberian localities. Delta de l’Ebre and Tunisia grouped together in the lower-left region of the plot, although with some dispersion and partial overlap between both Mediterranean samples. Overall, the ordination supports the central source-assignment result: Galicia is genetically closer to the Adriatic Sea than to the geographically nearer Atlantic reference population from Huelva.

**Fig 2.**
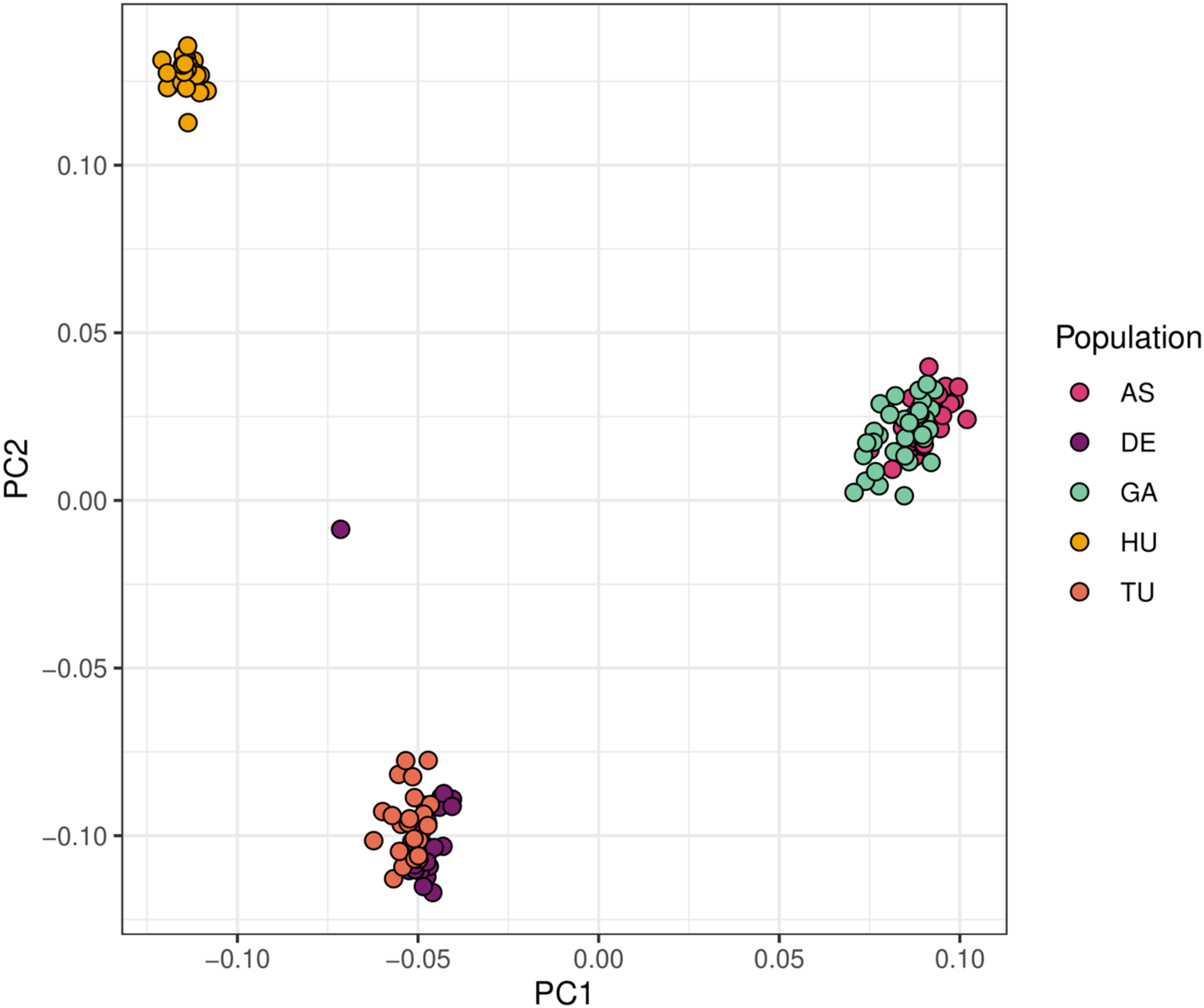
Score plot generated using pcadapt, showing individual genomic relationships among the five *Bolinus brandaris* sampling localities based on SNP variation. Points represent individual specimens and are coloured by sampling population: Adriatic Sea (AS), Delta de l’Ebre (DE), Galicia (GA), Huelva (HU) and Tunisia (TU). The plot shows close overlap between Galician and Adriatic individuals, clear separation of Huelva from Galicia despite both being Atlantic localities, and clustering of Delta de l’Ebre with Tunisia. This pattern supports an Adriatic genomic affinity for the Galician population rather than a relationship with the southern Iberian Atlantic sample.

K-means clustering of the 8,717 putatively neutral SNPs supported three main genetic clusters. The Bayesian Information Criterion reached its minimum at K = 3, separating the samples into: an Adriatic-Galician cluster comprising all Adriatic Sea and Galicia individuals (AS + GA; n = 67), a distinct Atlantic cluster corresponding exclusively to Huelva (HU; n = 27), and a Mediterranean cluster comprising Delta de l’Ebre and Tunisia (DE + TU; n = 57). This result directly addresses the source-assignment question: Galician individuals grouped with Adriatic specimens and not with the Atlantic Huelva sample, despite Huelva representing the nearest Atlantic reference locality included in the analysis (Fig 3A).

**Fig 3.**
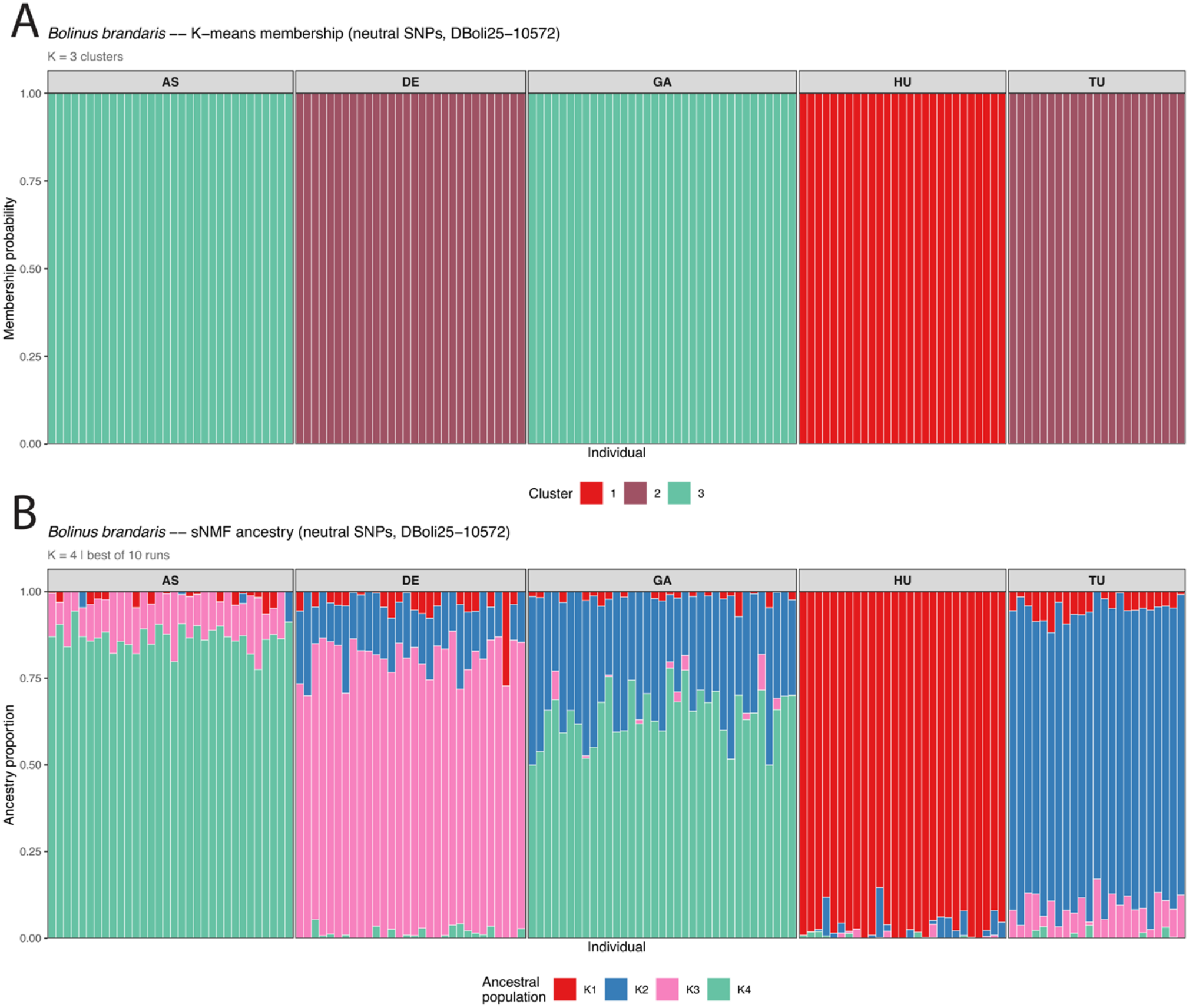
Population clustering of *Bolinus brandaris* based on 8,717 putatively neutral SNPs. **(A)** K-means clustering supported K = 3, separating individuals into three groups: Adriatic Sea and Galicia (AS + GA), Huelva (HU), and Delta de l’Ebre and Tunisia (DE + TU). **(B)** sNMF ancestry coefficients supported K = 4 and recovered the same two components central to source inference: a shared Adriatic–Galician cluster and an independent Huelva cluster. Additional structure was restricted to the Mediterranean samples, with Tunisia and Delta de l’Ebre separated into distinct components. Each vertical bar represents one individual, and colours indicate cluster membership or ancestry proportion. The neutral sNMF analysis provided a largely congruent result but recovered one additional component. The lowest cross-entropy value was obtained at K = 4. Under this solution, AS and GA again formed a single cluster (C4; n = 67), while HU formed an independent Atlantic cluster (C1; n = 27). The additional structure involved the Mediterranean samples: all Tunisian individuals grouped separately (C2; n = 23) from the 30 Delta de l’Ebre individuals, which formed a distinct western Mediterranean component (C3; n = 30). Thus, the two patterns most relevant to source inference — the shared AS–GA genomic component and the separation of HU — were stable across both K-means and sNMF, whereas the structure within the western and central Mediterranean samples was more method-dependent (Fig 3B; Table 2). Overall, the neutral clustering analyses indicate that the Galician population is not genetically aligned with the southern Iberian Atlantic sample from Huelva. Instead, Galicia consistently clusters with the Adriatic Sea, supporting an Adriatic source for the introduced Galician population and arguing against a scenario of gradual natural range expansion along the Atlantic Iberian coast.

**Table 2.** Neutral sNMF K = 4 cluster composition in *Bolinus brandaris*. Values indicate the number of individuals from each sampling population assigned to each neutral sNMF K = 4 cluster. The table merges the numerical cluster composition with the geographic interpretation of each cluster.

| **Cluster** | **Main population(s)** | **Geographic interpretation** | **AS** | **DE** | **GA** | **HU** | **TU** | **Total** |
|---|---|---|---|---|---|---|---|---|
| **C1** | HU | Atlantic (Huelva; distinct lineage) | 0 | 0 | 0 | 27 | 0 | **27** |
| **C2** | TU | Southern Mediterranean | 0 | 0 | 0 | 0 | 23 | **23** |
| **C3** | DE | Western Mediterranean | 0 | 30 | 0 | 0 | 0 | **30** |
| **C4** | AS + GA | Adriatic + Atlantic Galicia | 32 | 0 | 35 | 0 | 0 | **67** |

**Note.** AS = Adriatic Sea; DE = Delta de l’Ebre; GA = Galicia; HU = Huelva; TU = Tunisia. The C4 cluster is highlighted because it contains all Adriatic Sea and Galicia individuals and is therefore central to the source-assignment inference.

### 3.3 Candidate outlier structure

Analyses based on the 1,091 pcadapt candidate outlier loci revealed finer genomic subdivision than the neutral dataset. K-means clustering supported K = 5. Huelva formed a single unmixed cluster (n = 27). Delta de l’Ebre and Tunisia were distributed across two largely locality-associated clusters, one predominantly Delta de l’Ebre (28 DE + 2 TU; n = 30) and one predominantly Tunisia (21 TU + 2 DE; n = 23). Adriatic Sea and Galicia were also split across two mixed clusters, one comprising 18 AS and 21 GA individuals (n = 39) and the other 14 AS and 14 GA individuals (n = 28) (S1 Fig, panel A). Thus, as in the neutral analyses, Adriatic and Galician individuals remained grouped together, while Huelva retained a distinct Atlantic profile.

The sNMF analysis of candidate outlier loci supported a finer ancestry pattern, with the lowest cross-entropy at K = 5 (10 independent runs per K) (S1 Fig, panel B). This analysis differentiated Huelva and Tunisia as distinct components and recovered additional structure within Adriatic and Galician samples. Adriatic and Galician individuals remained closely associated but showed more complex ancestry profiles than in the neutral dataset. This pattern suggests that the candidate outlier dataset captures additional spatial genomic heterogeneity beyond the neutral demographic signal.

However, these results are interpreted cautiously. The pcadapt analysis identified 1,091 candidate outlier loci, whereas OutFLANK detected no significant outliers at q < 0.05, and no individual locus was corroborated by both methods. Therefore, the candidate outlier results should not be interpreted as definitive evidence of local adaptation. Instead, they are best treated as exploratory evidence of genomic heterogeneity, potentially reflecting a combination of spatially heterogeneous selection, residual demographic structure and/or method-specific sensitivity. Importantly, the candidate outlier analyses do not alter the principal source-assignment conclusion: Galicia remains genomically associated with the Adriatic Sea and not with the Atlantic Huelva sample.

### 3.4. Diagnostic classification

Cross-validated classification accuracy increased with the number of FST-ranked neutral SNP loci included in the assignment panel. With 70% of individuals used for training, overall accuracy already exceeded 95% using 100 neutral SNP loci, reaching 96.06% (s.d. = 2.23%). At 251 SNP loci, overall assignment accuracy increased to 98.41% (s.d. = 1.70%). Accuracy at this panel size was 98.75% for C1 (HU), 92.38% for C2 (TU), 99.26% for C3 (DE) and 100% for C4 (AS + GA). The Adriatic–Galician cluster was therefore highly diagnosable, reaching complete assignment accuracy with 50 SNP loci and retaining this accuracy in larger panels. The SNP-locus panel sizes correspond to larger counts of allele-encoded variables (e.g. 251 loci approximately 500 variables); throughout, panel sizes are expressed as SNP loci. These results support the robustness and distinctiveness of the AS–GA genomic component, but should be interpreted as diagnostic validation of cluster separability rather than independent evidence of invasion origin, because the reference groups were defined from the same genotype dataset used for classification (S2 Fig; S2 Table).

## 4. Discussion

### 4.1. Genomic support for an Adriatic origin

The main finding of this study is that genome-wide SNP data consistently associate the non-native Galician population of *B. brandaris* with the Adriatic reference sample. This pattern was recovered across complementary analyses of the putatively neutral dataset: K-means clustering grouped all Galician individuals with the Adriatic Sea (Po Delta), and neutral sNMF recovered the same Adriatic-Galician component while placing Huelva in an independent Atlantic cluster. The result provides the first direct genomic test of the pathway proposed from historical and biogeographic observations and identifies the Adriatic Sea as the best-supported source region among the sampled alternatives [9]. The comparison with Huelva is central to the biological interpretation. If the Galician population reflected a simple scenario of stepwise northward expansion along the Atlantic Iberian coast, Galicia would be expected to show its strongest affinity to an Atlantic Iberian reference population, or at least to occupy an intermediate position between southern Atlantic and Mediterranean samples. Instead, Galicia shared its major neutral genomic component with the geographically distant Adriatic sample and was clearly separated from Huelva. This pattern argues against gradual expansion from the southern Iberian Atlantic and supports a long-distance origin, while acknowledging that no finite reference panel can exclude every unsampled source population [3, 23, 24].

The strength of the result lies in the concordance among analyses rather than in any single clustering output. The pcadapt score plot, neutral K-means clustering, neutral sNMF ancestry coefficients and diagnostic classification all recover the same key contrast: AS and GA form a coherent genomic group, whereas HU is distinct. By contrast, the finer structure involving Delta de l’Ebre and Tunisia varies between K-means and sNMF. This distinction is important for framing the paper: the AS-GA association is the stable signal relevant to source inference, whereas the Mediterranean subdivision is secondary and should not distract from the principal invasion question.

### 4.2. A human-mediated pathway

An Adriatic source is consistent with the historical evidence linking non-native mollusc occurrences in Galicia to shellfish culture and associated transfers. Bañón et al. [9] reported the Galician occurrence of *B. brandaris* in a broader context of non-native molluscs and noted that both *B. brandaris* and the banded murex *H. trunculus* had been associated with material linked to Italian oyster transfers. The present genomic results strengthen that interpretation by showing that the Galician population is not simply an outlying Atlantic component of the native range, but instead clusters with the Adriatic sample.

The most parsimonious explanation is therefore human-mediated transport, most plausibly associated with shellfish movements, rather than natural range expansion. Nevertheless, the distinction between source region and vector should be kept explicit. The genomic data identify the Adriatic Sea as the closest sampled source region, but they do not, by themselves, demonstrate the precise transport mechanism [23, 25, 26]. The inference of shellfish-mediated introduction rests on the convergence between the genomic result, the historical context of shellfish transfers and previous observations of associated non-native molluscs [9, 23, 25].

The potential transported stage also deserves attention. The proposed pathway does not require sustained long-distance planktonic dispersal from the Adriatic to Galicia. Species-specific observations in *B. brandaris* indicate that eggs are deposited inside protective vasiform capsules assembled into masses, with nurse eggs consumed by developing embryos; hatching occurred approximately two months after spawn collection; hatched larvae swam using the velum but did not feed during the first two weeks after hatching; and settlement occurred at around 1.5 mm shell length [11]. These observations make transport of egg capsules attached to shellfish shells or other associated hard material, and possibly early juveniles, a biologically plausible mechanism. Comparable evidence from *H. trunculus* also supports a limited-dispersal life history: Lahbib et al. [12] documented encapsulated non-planktonic development, nurse-egg feeding, a 52-day incubation period and hatchlings that retained the velum only briefly before completing metamorphosis; although some hatchlings could swim briefly after removal from the capsule, they did not remain long in the water column. Together, these life-history traits strengthen the plausibility of shellfish-mediated transport of egg masses or early juveniles and weaken the expectation that introduction occurred through a long-lived planktonic larval stage.

This distinction is particularly relevant for biosecurity. Genetic and genomic tools are increasingly recommended for the assessment and management of marine non-indigenous species because they can identify likely source regions, distinguish human-mediated introductions from natural range shifts and guide targeted surveillance [23, 25, 26]. In the present case, the genomic evidence points to a pathway that is operationally relevant: monitoring and traceability associated with shellfish movements may provide a more effective biosecurity strategy than monitoring predicated on a gradual Atlantic range expansion of the Galician population.

### 4.3. Neutral structure, outliers and analytical scope

The source inference is based primarily on the 8,717 putatively neutral SNPs because the central question concerns demographic origin and invasion pathway rather than adaptive divergence. Neutral markers provide the most appropriate basis for reconstructing population relationships when the objective is to identify the most likely source region, whereas loci potentially affected by spatially heterogeneous selection may overemphasise local environmental contrasts [3, 4, 23]. The neutral analyses were also the most consistent across methods, recovering the AS–GA association and the separation of HU in both K-means and sNMF.

The 1,091 pcadapt candidate outliers revealed finer genomic subdivision than the neutral dataset, but these results should be interpreted cautiously. pcadapt and OutFLANK did not corroborate any individual outlier locus, and the candidate outlier set may reflect spatially heterogeneous selection, residual demographic structure, method-specific sensitivity or a combination of these processes [18, 19]. These loci are therefore best reported as exploratory evidence of genomic heterogeneity rather than as confirmed evidence of local adaptation. Importantly, the candidate outlier analyses do not contradict the main source-assignment result: Galicia remains more closely associated with the Adriatic sample than with Huelva.

The diagnostic classification analysis adds a useful measure of cluster separability. The AS–GA component was the most readily diagnosable group, achieving complete assignment accuracy with panels of 50 or more FST-ranked neutral SNP loci. This reinforces the view that the Adriatic–Galician component is not a weak or ambiguous clustering artefact. However, because the reference groups used for classification were derived from the same genotype dataset, this analysis should not be presented as independent proof of geographic origin. Its main value is to quantify how strongly the inferred clusters can be recovered once defined.

### 4.4. Native-range complexity and analytical limitations

The principal limitation of the study is geographic coverage. A single Adriatic locality supports the Adriatic Sea as the best-supported source region among the sampled alternatives, but it cannot identify the precise donor locality, distinguish a single introduction from repeated transfers, or rule out unsampled populations that are genetically similar to the Po Delta sample. These are common limitations in invasion-genetic reconstruction, where founder effects, admixture, unsampled sources and recurrent introductions can complicate inference [24, 27].

The sampling years also differ among regions, with samples collected between 2022 and 2025. Such temporal differences are unlikely by themselves to generate the strong AS–GA versus HU contrast, particularly because the same signal was recovered across independent clustering frameworks. Nonetheless, temporal replication would strengthen future inference by separating stable spatial structure from short-term allele-frequency variation, founder effects or ongoing introduction dynamics.

A related consideration is that sampling year and DArTseq sequencing batch are partly confounded with locality. The 2022 Huelva, Delta de l’Ebre and Adriatic samples were generated in one sequencing batch, whereas the Galician and Tunisian samples, together with temporal replicates from the other localities, were generated in a second batch. SNP discovery and genotype calling were performed jointly across batches, which should reduce the risk of batch-specific marker ascertainment, but this does not entirely exclude differences arising during library preparation or sequencing. Importantly, the central result is not consistent with a simple batch artefact: Galicia grouped with the Adriatic sample despite these samples belonging to different sequencing batches. Nevertheless, future analyses based on geographically denser, temporally replicated and batch-balanced sampling would help separate stable spatial structure from short-term temporal or technical effects. This interpretation was supported by the batch-control analysis: plate/cohort grouping explained 1.9% of genetic variance, although this estimate cannot separate the effects of sequencing plate and sampling cohort, and the AS–GA pair was the least differentiated pair in the dataset despite belonging to different DArTseq plates. These results are summarised in S3 Table.

### 4.5. Implications and next steps

The additional structure detected among the Mediterranean samples should be treated as ancillary to the Galician source hypothesis. In the neutral analyses, K-means grouped Delta de l’Ebre and Tunisia together at K = 3, whereas sNMF separated them into distinct components at K = 4. Candidate outlier analyses further resolved fine-scale structure, including partial DE–TU separation and additional mixed AS–GA components. These patterns may reflect genuine regional differentiation, local demographic effects, environmental heterogeneity or technical sensitivity of the outlier dataset, but they do not affect the central conclusion that Galicia is consistently associated with the Adriatic sample and not with Huelva.

The study illustrates how a compact population genomic design can resolve a long-standing marine invasion question. Historical observations suggested an Adriatic connection for Galician *B. brandaris*, but occurrence data alone could not distinguish this hypothesis from natural northward expansion along Atlantic Iberia. By comparing Galicia with an Atlantic reference population and multiple Mediterranean candidates, the analysis directly tests those alternatives and supports a human-mediated Adriatic source. This is precisely the kind of question for which genome-wide data are valuable in invasion biology [3–6, 25, 26].

Further work should focus on resolution rather than on retesting the broad conclusion. Denser sampling within the Adriatic Sea, especially from shellfish-producing or historically connected areas, would help determine whether the Galician population derives from a specific donor locality or from a broader Adriatic genetic pool. Additional Atlantic Iberian localities would further test whether any unsampled Atlantic population resembles Galicia more closely than Huelva does. Finally, temporal sampling in Galicia would help determine whether the population reflects a single founder event followed by local persistence, recurrent introductions or demographic expansion after establishment.

## 5. Conclusion

Genome-wide SNP data support an Adriatic origin for the non-native Galician population of *B. brandaris* and contradict the simplest hypothesis of gradual northward expansion from southern Atlantic Iberia. Across neutral population structure analyses, Galicia consistently grouped with the Adriatic Sea and remained distinct from Huelva. Together with historical evidence of shellfish-associated introductions, this pattern points to human-mediated transport from the Adriatic region as the most plausible pathway. Broader geographic and temporal sampling will be needed to identify the precise donor locality and determine whether introduction was single or recurrent, but the principal source-region inference is stable across the neutral genomic analyses presented here.

## Ethics

Ethical approval was not required for research on this marine invertebrate. Sampling complied with applicable local and national regulations.

## Data accessibility

The filtered and unfiltered SNP matrices, sample metadata, analysis scripts and figure source files have been archived in Zenodo for peer review at https://doi.org/10.5281/zenodo.23123183. The archived dataset is currently restricted for review and will be made publicly available upon acceptance or before publication.

## Authors’ contributions

L.B.: formal analysis, methodology, visualisation, writing—review and editing; M.B.: investigation, resources, writing—review and editing; Y.L.: investigation, resources, writing—review and editing; M.R.: investigation, funding acquisition, resources, writing—review and editing; C.R.: conceptualisation, funding acquisition, project administration, supervision, writing—original draft, writing—review and editing. All authors approved the submitted version and agree to be accountable for their contributions.

## Acknowledgements

We thank Oscar Moreno from the Instituto de Investigación y Formación Agraria y Pesquera of the Andalusian Government for sample collection and logistical support. We thank Ángeles Longa (Consello Regulador do Mexillón de Galicia) for facilitating sample collection in O Grove through her contacts with local shellfish harvesters. This work contributes to the Institut de Ciències del Mar “Severo Ochoa Centre of Excellence” accreditation CEX2024-001494-S, funded by AEI 10.13039/501100011033 of the Spanish Ministry of Science and Innovation.

AI-assisted editing

Claude and ChatGPT were used to assist with language editing, code preparation, consistency and reference auditing, and figure preparation. No primary observations or genotypes were generated using AI. The authors reviewed the assisted work, checked the analyses and interpretations against the underlying data and retained responsibility for the final manuscript. No AI tool is listed as an author.

